# Manipulation of lateral hypothalamus orexin/hypocretin neurons’ activity impacts sleep similarly in male and female mice, but has sex-specific effects on memory consolidation

**DOI:** 10.64898/2026.12.28.775300

**Authors:** Alexis Vega Medina, J. Nate Neeley, Joelle Chiu, Anna Wirthlin, Sydney Markel, Nejra Terzic, Nader Fawaz, Sara J Aton

## Abstract

Orexin/hypocretin (Ox/Hcrt) signaling in the brain is a key regulator of sleep behavior, and recent studies suggest that it also plays a regulatory role in cognition. However, it is unclear whether known sex differences in the Ox/Hcrt system have an impact on these processes. We compared the effects of bidirectional chemogenetic manipulations of lateral hypothalamus Ox/Hcrt neuron activity on the sleep and memory functions of male and female mice. Mice expressing excitatory or inhibitory chemogenetic receptors (hM3Dq or hM4Di) or a control vector in Ox/Hcrt neurons underwent training on two sleep-dependent memory tasks, after which they were administered receptor ligand to manipulate Ox/Hcrt neuron activity. Over the first 3 h following training on either object-location memory or contextual fear memory tasks, both male and female hM3Dq-expressing mice tended to sleep less than same-sex controls. However, chemogenetic activation had opposite effects on memory consolidation on male vs. female mice. Despite the well-established sleep-dependence of contextual fear memory, disruption of post-learning sleep was associated with disrupted fear memory in female mice only. In contrast, fear memory consolidation measures in male mice tended to improve, rather than degrade, following chemogenetic activation of Ox/Hcrt neurons in male mice. Thus, post-training Ox/Hcrt activation disrupts sleep similarly in males and females but alters fear memory consolidation in a sex-specific manner. These findings highlight the importance of comparing how circuit-level and behavioral state manipulations affect cognitive functions in males vs. females.

**Significance Statement:** Studies using animal models and human participants have consistently shown a benefit of sleep for memory storage, with implications for human health and cognition. Orexin/hypocretins, neuropeptides released by lateral hypothalamic neurons, are known to regulate sleep – promoting wakefulness - and play a role in cognition. Recent findings have indicated sex differences in this neuropeptide signaling pathway, but the functional implications of these differences are completely unknown. We find that manipulation of orexin/hypocretin signaling in the hours following learning differentially affects fear memory consolidation in male and female mice, despite similar effects on post-learning sleep.

## Introduction

Much of our mechanistic understanding of hippocampus-dependent memory processing has come from studies using males only (Beery and Zucker, 2011), despite clear evidence from both rodent and human studies that memory processing differs between males and females (Mackiewicz et al., 2006; Young et al., 2013; Keiser et al., 2016; Nogueira Lotz et al., 2025). Even under conditions where performance of memory tasks is similar between the sexes, substantial sex differences in the circuit-level and cellular processes that accompany the various stages of memory processing (e.g., encoding, consolidation, and retrieval)(Sase et al., 2019; Martin et al., 2021; Mizuno et al., 2022; McDonald et al., 2026). Many of the mechanisms thought to contribute to hippocampus-dependent memory processing are affected by brain state. For example, post-learning sleep is required for the consolidation of spatial and episodic memories (Graves et al., 2003; Vecsey et al., 2009; Havekes et al., 2016; Qureshi and Jha, 2017; Ognjanovski et al., 2018; Delorme et al., 2021a). The effects of sleep on consolidation involve both intrahippocampal biogenesis and network-level effects (Ognjanovski et al., 2017; Raven et al., 2018; Delorme et al., 2021a; Delorme et al., 2021b; Wang et al., 2024; Raven et al., 2025; Aton, 2026) and systems-level processes (Diekelmann and Born, 2010; Rasch and Born, 2013; Boyce et al., 2016; Xia et al., 2017; Puentes-Mestril et al., 2019; Chandra et al., 2023). However, much of the research focused on sleep-dependent consolidation mechanisms has been done using male mice only. While sleep architecture varies between male and female rodents and between men and women (Silva et al., 2008; Swift et al., 2020; Choi et al., 2021; Dib et al., 2021; Lok et al., 2024; Mannino et al., 2024), very little is known about sex differences in sleep-dependent memory processes and underlying neural mechanisms (McDevitt et al., 2014; Sattari et al., 2017; Baker et al., 2019).

Orexin/hypocretins (Ox/Hcrts) are produced by neurons in the lateral hypothalamus, perifornical, and posterior hypothalamic areas. These neuropeptides are key regulators of arousal and sleep–wake transitions (de Lecea et al., 1998; Sakurai et al., 1998; Saper et al., 2005; Adamantidis et al., 2007). Ox/Hcrt is released throughout the brain during arousal and spontaneous wakefulness, and experimental chemogenetic activation of Ox/Hcrt neurons using DREADDs has been shown to increase wake time, while chemogenetically inhibiting them reduces wakefulness (Sasaki et al., 2011). Possible sex differences in the Ox/Hcrt system’s structure and function have been observed in both human subjects and rodent models. For example, female rats have greater Ox/Hcrt neuron activity and CSF peptide concentrations than males (Grafe et al., 2017). Similarly, some, but not all, studies have found higher CSF Ox/Hcrt in women vs. men (Arihara et al., 2001; Schmidt et al., 2013). However, it remains unclear whether these potential Ox/Hcrt system differences translate to sex differences in sleep architecture.

Manipulation of the Ox/Hcrt system affects various aspects of cognition. For example, chemogenetically activating Ox/Hcrt neurons improves spatial short term memory (i.e., T-maze alternation after a five-minute retention interval) but does not affect short term novel object recognition (Aitta-Aho et al., 2016). Ox/Hcrt neurons become more active in anticipation of reward during a Go/NoGo task, but optogenetic activation of the Ox/Hcrt during cueing increases the rate of impulsive, incorrect responses and degrades overall performance (Tyree et al., 2023). These findings suggest that modulation of the Ox/Hcrt population’s activity is critical for short term spatial memory retention, attentional mechanisms, and selection of appropriate responses during cognitive tasks associated with arousal. Ox/Hcrt signaling in the medial entorhinal cortex is essential for long-term object-location memory (OLM) encoding - with projection-specific activation of Ox/Hcrt terminals during encoding improving performance and inhibition degrading it - but is apparently uninvolved in OLM recall (Liao et al., 2024). Similarly, Ox/Hcrt signaling in the amygdala facilitates cued fear memory encoding, but is not essential for cued fear memory consolidation or recall. On the other hand, elevated Ox/Hcrt neuron activity may degrade long-term memory consolidation by interfering with post-learning sleep. Intermittent optogenetic activation of orexin neurons after object exploration fragments sleep and disrupts next-day novel object recognition (Rolls et al., 2011). Experimental sleep disruption in the hours following single-trial contextual fear conditioning or object-location memory training consistently impairs long-term memory storage (Graves et al., 2003; Vecsey et al., 2009; Prince et al., 2014; Havekes et al., 2016; Qureshi and Jha, 2017; Ognjanovski et al., 2018; Delorme et al., 2021a; Wang et al., 2024). This sleep disruption is associated with activation of Ox/Hcrt projections to the dorsal hippocampus - a structure critical for consolidation of these memories (Delorme et al., 2021b). It is unclear whether these other forms of sleep-dependent memory consolidation are likewise affected by post-learning manipulations of Ox/Hcrt neuron activity levels. Moreover, it is generally unknown how potential sex differences in the Ox/Hcrt system may affect the relationship between Ox/Hcrt activation levels and successful memory storage. To begin to address these questions, we expressed excitatory (hM3Dq) and inhibitory (hM4Di) DREADDs in lateral hypothalamus Ox/Hcrt neurons to chemogenetically manipulate orexin neuron activity in the hours following contextual fear conditioning and object location memory training. We compared the effects of these manipulations on the post-learning sleep architecture and memory consolidation metrics in male vs. female mice. Our findings suggest that the effects of Ox/Hcrt activity manipulations on memory consolidation, but not post-learning sleep architecture, are sex- and task-specific.

## Materials and Methods

### Animals and experimental design

Ox/Hcrt-Cre transgenic male and female mice on a C57Bl6/J genetic background (*Hcrt^IRES-Cre^*; generously provided by Dr. Gina Leinninger, Michigan State University)(Dawson et al., 2023) were group-housed on a 12 h: 12 h light:dark cycle (lights on 9:00am to 9:00pm) at a constant temperature (22 ± 2 °C). Each had *ad libitum* access to food and water and was housed in standard ventilated cages with compressed paper bedding and Enviro-dri nesting material. Mice underwent stereotaxic surgery as young adults (∼8-12 weeks old) and behavioral testing ∼2-3 months later (males and females were 5.8 ± 0.5 months and 5.9 ± 0.2 months old at the time of testing, respectively; mean ± SEM). All husbandry and experimental procedures were approved by the [Author University] Institutional Animal Care and Use Committee.

### AAV transduction of lateral hypothalamus

Cre-dependent AAV9 vectors (titer of ≥1×10¹³ vg/mL) were delivered bilaterally into the lateral hypothalamus (1 µL per hemisphere) of Ox/Hcrt-Cre mice to express the excitatory DREADD hM3Dq-mCherry (pAAV-hSyn-DIO-hM3D(Gq)-mCherry; Addgene 44361), the inhibitory DREADD hM4Di-mCherry (pAAV-hSyn-DIO-hM4D(Gi)-mCherry; Addgene 44362), or - as a control - mCherry alone (pAAV-hSyn-DIO-mCherry; Addgene 50459) in Ox/Hcrt neurons. Stereotaxic coordinates (from bregma) for AAV injections were: AP −1.4 mm, ML ±0.8 mm, DV - 5.5 to −5.0 mm. AAV vectors were delivered at a rate of 100nL/min under isoflurane anesthesia, after which the injection needle was left in place for 2 min before withdrawal. Each mouse was administered ketofen (5 mg/ kg s.c.) just prior to surgery, and 24 h and 48 h after surgery.

### Handling, behavioral tests and chemogenetic manipulations

For chemogenetic manipulations, clozapine-N-oxide (CNO; Tocris #4936; 3 mg/kg in sterile saline with 0.5% DMSO) was administered to all mice i.p. immediately after memory task training, as described previously (Ognjanovski et al., 2017; Delorme et al., 2021b).

#### Object location memory (OLM) task

OLM training and testing occurred within a 40 × 30 × 30 cm (L × W × H) arena with black PVC walls (two of which displayed a high-contrast spatial cue), an open top and a white PVC bottom. Mice were single-housed and habituated to daily handling (3 days, 5 minutes per day) prior to training. Starting at lights on (ZT0), 24 h before training, each mouse was placed in the empty OLM arena and allowed to explore for 5 min. At lights on the following day, mice were again placed in the OLM arena with two identical objects, which were placed symmetrically within the arena, and allowed to explore the objects while being video monitored for 10 mins. CNO (3 mg/kg i.p.) was administered immediately after training, as mice were returned to their home cage. This administration strategy targeted chemogenetic manipulations of Ox/Hcrt neurons’ activity to the first few hours of sleep-dependent OLM consolidation – in which sleep is essential for consolidation (Vecsey et al., 2009; Prince et al., 2014; Havekes et al., 2016). OLM testing occurred 24 h later, at lights on the following day. During testing, mice were placed into the arena with the previously explored objects, with one object moved diagonally from its previous location. After 10 mins of video monitoring during free exploration of the moved and unmoved objects, mice were returned to their home cage. The entire OLM arena and objects were cleaned with 10% ethanol before and after each trial.

To quantify OLM, object exploration behavior was scored independently a blind observer from video recordings made during training and testing. Exploration for each of the two objects was quantified, in s, as time spent with the nose directed toward an object and within 2 cm of it (including physical touching and sniffing of the object, but excluding time spent on top of an object in rare occurrences of climbing). Mice with total exploration time (i.e., for both objects combined) < 10 s during either training or testing were excluded from subsequent analysis (*n* = 2 mice). A discrimination index (DI) was calculated for both training and testing periods as a metric of preference for the moved object, i.e., DI = (moved - unmoved) / (moved + unmoved) exploration time. A change in DI (ΔDI) between training and testing was calculated for each mouse to measure consolidation of OLM.

#### Contextual fear conditioning (CFC) and contextual fear memory (CFM) testing

One week following OLM training and testing, starting at lights on, each mouse underwent single-trial CFC by being individually placed in a Med Associates 18.8 × 24.9 × 29.5 cm (L × W × H) fear conditioning chamber with metallic walls and a metal grid floor. Each mouse was video monitored while being allowed to explore the chamber for 2.5 min, after which they received a single 2-s, 0.75 mA foot shock. 28 s later, each mouse was removed from the chamber and administered CNO (3 mg/kg i.p.) before being returned to their home cage. As with OLM, this administration strategy targeted chemogenetic manipulations of Ox/Hcrt neurons’ activity to the first few hours of sleep-dependent OLM consolidation – in which sleep is essential for consolidation (Graves et al., 2003; Qureshi and Jha, 2017; Ognjanovski et al., 2018; Delorme et al., 2021a; Wang et al., 2024). At lights on the following day (i.e., 24 h later), mice underwent CFM testing, during which they were placed in the same conditioning chamber for 5 min, to record freezing behavior. The entire chamber was cleaned with 10% ethanol before and after each trial.

Recorded freezing behavior was scored by a blinded observer during the pre- and post-shock periods of CFC, and during CFM testing. The proportion of each period spent in freezing was calculated as a percentage of total time. As a metric of successful CFM consolidation, for each mouse we calculated a Δ freezing value, where Δ freezing = (% freezing during CFM testing) - (% freezing during pre-shock period in CFC).

### Quantification of post-training sleep

Apparent sleep behavior (sustained crouched posture without movement while nesting) was scored in real time by a trained observer, in 5-min intervals, across the first 3 h following training on both tasks (OLM and CFC). This measurement strategy quantifies sleep amounts after learning non-invasively, and compares favorably with polysomnographic recording (Martinez et al., 2023). Total sleep duration over the 3-h monitoring window was calculated both as total time (in min) and as a percentage of monitored time. Sleep latencies were calculated for each mouse after each task as the time to first ≥ 5-min sleep interval following return to the home cage. One hM3Dq mouse which did not sleep across the 3-h monitoring interval post-CFC was assigned a 180 min sleep latency (**Figure 3**).

### Immunohistochemical quantification of chemogenetic manipulations

Following CFC testing, each mouse was returned to its homecage for 1 h, after which they were administered CNO (3 mg/kg i.p.). To assess effects of chemogenetic interventions on c-Fos expression in AAV-transduced neurons, 30 minutes after CNO administration, mice were transcardially perfused 1.0x phosphate buffered saline (PBS) followed by 4% paraformaldehyde (PFA). Perfused brains were post-fixed overnight in 4% PFA at 4°C. The following day, brains were sectioned coronally at 100 µm thickness using a Leica VT1200S vibratome. Multiple sections containing lateral hypothalamus (approximately 1.7-2.2 mm posterior to Bregma) were taken from each mouse for immunohistochemical processing. These sections were incubated overnight in StartingBlock™ Blocking Buffer (Thermo Scientific 37538) with 1.0% Triton X-100 (1.0% SBT) at 4°C on an orbital shaker, then rinsed 3 × for 1 h in PBS with 0.5% Triton X-100 (0.5% PBST). Sections were incubated for 3 days with rabbit-anti-c-Fos (Abcam ab134122, 1:500) and an Alexa Fluor 594-conjugated anti-mCherry (ThermoFisher M11240, 1:500) in 0.1% SBT at 4°C on an orbital shaker, followed by 3 1-h rinses in 0.5% PBST and 2 days of incubation with goat anti-rabbit-Alexa Fluor 488 (Invitrogen A-11008, 1:500) in 0.1% SBT at 4°C. Immunostained sections underwent 3 additional 1-h rinses in 0.5% PBST before being coverslipped in PBS and mounted using Prolong Diamond mountant (Thermo Fisher P36970). Images for quantification of c-Fos immunostaining in AAV-transduced neurons were acquired using a Zeiss LSM 880 confocal microscope with a 10× objective. A blinded scorer quantified the number of virally transduced (i.e., mCherry^+^) neurons per section per animal, as well as the proportion of c-Fos^+^ mCherry^+^ neurons.

### Data analysis and presentation

All data were analyzed using R and GraphPad Prism (version 11.1.0). The proportion of c-Fos^+^mCherry^+^ cells after CNO administration was analyzed using a binomial mixed-effects model with mouse as a random intercept and Holm-adjusted *post hoc* comparisons. Total post-training sleep, sleep architecture, and memory test outcomes (i.e., Δ freezing, Δ DI) were analyzed using Type-III 2-way ANOVA, with condition and sex as factors. Hourly sleep was analyzed separately for each task using a mixed ANOVA with hour as a within-mouse factor and condition and sex as between-mouse factors, and a Greenhouse-Geisser correction.Pearson correlations were used to assess associations across tasks and between sleep and behavior.

Figures for memory test outcomes, post-training sleep, and sleep-behavior associations were generated using RStudio (version 2025.09.1+401).

## Results

### Chemogenetic manipulations of lateral hypothalamus Ox/Hcrt neurons’ activity modifies post-learning sleep time

To test the relationships between lateral hypothalamus Ox/Hcrt neuron activity, post-learning sleep architecture, and sleep-dependent memory consolidation, we expressed the inhibitory DREADD hM4Di, the neuron-activating DREADD hM3Dq, or an mCherry control vector in a Cre-dependent manner in the lateral hypothalamus of male and female Ox/Hcrt-Cre transgenic mice (Dawson et al., 2023). Effects of chemogenetic manipulations during consolidation were assessed in the context of two sleep-dependent memory tasks - object-location memory (OLM)(Vecsey et al., 2009; Havekes et al., 2016) and contextual fear memory (CFM)(Graves et al., 2003; Vecsey et al., 2009; Qureshi and Jha, 2017; Ognjanovski et al., 2018; Delorme et al., 2021a; Wang et al., 2024) (**Figure 1A**) - in which sleep in the first several hours following learning is essential for proper memory storage. For both OLM and CFM tasks, mice were single-housed and habituated to daily handling prior to training. Training and testing occurred at lights on (Zeitgeber time [ZT]0), at the beginning of the daily rest phase. For OLM training, mice were placed into a behavioral chamber with two identical, symmetrically-positioned objects, which they were allowed to explore freely for 10 min. For CFM training, mice underwent single-trial contextual fear conditioning (CFC) in a novel conditioning chamber, which they were allowed to explore for 2.5 min, prior to receiving a single foot shock through the grid floor. Following learning on the two tasks, DREADD agonist clozapine-N-oxide (CNO) was administered i.p. to each mouse, after which sleep architecture for each mouse was scored visually (in 5-min intervals) for the next 3 h. CNO administration was effective at reducing and increasing the activity-driven expression of immediate early gene protein product c-Fos in hM4Di- and hM3Dq-transduced lateral hypothalamic neurons, respectively, as shown in **Figure 1B**.

**Figure 1:**
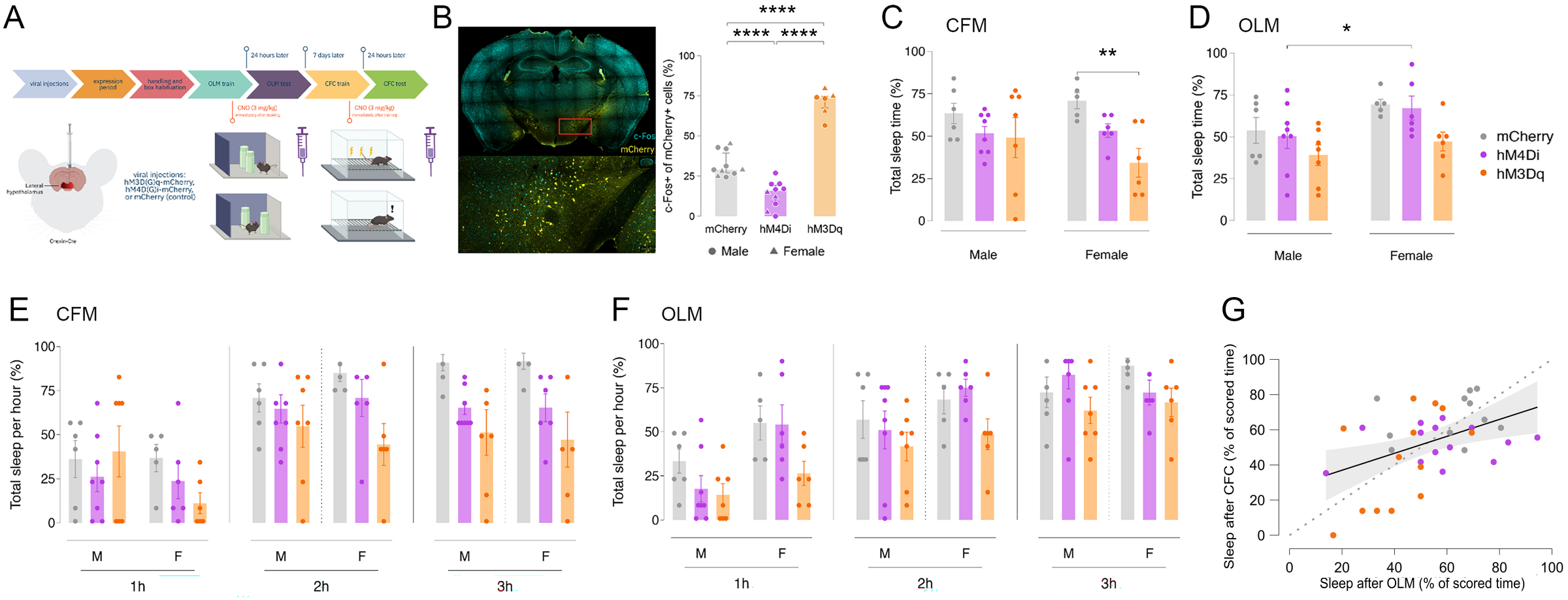
Chemogenetic activation of lateral hypothalamus Ox/Hcrt neurons suppresses sleep after training on memory tasks. ***A*** - Ox/Hcrt-Cre transgenic male and female mice received bilateral injections of a Cre-dependent AAV vector to express hM3Dq, hM4Di or mCherry in lateral hypothalamus Ox/Hcrt neurons. Mice were trained on two behavioral tasks - OLM, and 1 week later, CFM - at the beginning of the rest phase (lights on). CNO was administered immediately after training on both tasks and post-learning sleep was scored visually over the next 3 h. Behavioral testing was carried out 24 h after training to assess memory retention. ***B -*** Immunohistochemical quantification of c-Fos expression in AAV-transduced lateral hypothalamus neurons. **** indicates Holm-corrected *p* < 0.0001. ***C-D -*** Total sleep over the 3 h after CNO administration, post-CFM (***C***) and post-OLM (***D***) training, as a percentage of the 3-h measurement interval. ** indicates *p* < 0.01 for mCherry vs. hM3Dq, Šidák’s *post hoc* test, * indicates 2-way ANOVA main effect of experimental condition, *p* = 0.022. ***E-F -*** Sleep in each of the 3 h after CNO administration, post-CFM (***E***) and post-OLM (***F***) training. ***G -*** Sleep time over the 3 h following CNO administration is shown for individual mice (*n* = 38) following both tasks. Across the 3 experimental groups, sleep after the two tasks was positively correlated (Pearson’s *r* = 0.45, *p* = 0.005).

Chemogenetic manipulations following both learning tasks affected the total amount of time spent in sleep (2-way ANOVA, main effect of experimental condition for post-CFC sleep: *F*(2, 32) = 5.60, *p* = 0.0082, *η^2^_p_* = 0.26; **Figure 1C** and main effect of condition for post-OLM training sleep: *F*(2, 32) = 4.28, *p* = 0.022, *η^2^_p_* = 0.21; **Figure 1D**). This effect was due to an apparent decrease in total sleep time in hM3Dq-expressing mice, which was statistically significant for female mice after CFC (vs. female mCherry controls, *p* < 0.01, Šidák’s *post hoc* test), with a similar trend after OLM training (vs. female mCherry controls, *p* = 0.13). While post-OLM sleep time differed between males and females independent of experimental condition (main effect of sex: *F*(1, 32) = 5.89, *p* = 0.021, *η^2^_p_* = 0.16; condition × sex interaction: *F*(2, 32) = 0.24, *p* = 0.79, *η^2^_p_* = 0.015) - with females sleeping more - for post-CFC sleep, there was no significant main effect of sex (*F*(1, 32) = 0.10, *p* = 0.75, *η^2^_p_* = 0.003) or condition × sex interaction (*F*(2, 32) = 1.21, *p* = 0.31, *η^2^_p_* = 0.07). An hour-by-hour analysis of post-learning sleep following CNO administration (**Figure 1E-F**) indicated significant main effects of time and experimental condition after both CFC (mixed ANOVA; within-subject, Greenhouse–Geisser corrected *p* < 0.001 and *p* = 0.004, respectively) and OLM training (corrected *p* < 0.001 and *p* = 0.02, respectively). However, main effects of sex and sex × time interaction effects were present only after OLM training (*p* = 0.020 and *p* = 0.021, respectively, with a trend for sex × condition × time interaction: *p* = 0.079). We found that for individual animals trained on both tasks, the amount of time spent in sleep following training was fairly consistent. The percentage of the 3-h post-CFC measurement interval each mouse spent visibly asleep was positively correlated with the percentage of time spent asleep after OLM training (Pearson’s *r* = 0.45, *p* = 0.005, *n* = 38 male and female mice across all 3 experimental conditions; **Figure 1G**). From these findings, we conclude that chemogenetic activation of lateral hypothalamus Ox/Hcrt neurons generally tends to reduce sleep after learning. However, due to variability in the extent to which sleep is suppressed across mice (and likely also due to the sensitivity of our sleep measurement), the effects of hM3Dq activation are most obvious in females following CFC.

To further test for effects of chemogenetic manipulations on post-learning sleep, we also compared sleep architecture features - i.e., apparent sleep latency, duration and number of apparent sleep bouts, and total number of sleep/wake transitions (**Figure 2** and **Figure 3**). Consistent with our finding of greater sleep time overall in female mice after OLM training (**Figure 1**), post-learning sleep latencies for female mice were shorter than for males across all DREADD conditions after OLM training (2-way ANOVA, main effect of experimental condition: *F*(2, 32) = 2.25, *p* = 0.12, *η^2^_p_* = 0.12, main effect of sex: *F*(1, 32) = 13.04, *p* = 0.001, *η^2^_p_* = 0.29; (**Figure 2A-B**). This effect of sex on sleep latency was not present after CFC (2-way ANOVA, main effect of experimental condition: *F*(2, 32) = 2.16, *p* = 0.131, *η^2^_p_* = 0.119, main effect of sex: *F*(1, 32) = 0.005, *p* = 0.942, *η^2^_p_* < 0.001; (**Figure 3A-B**). In general, while there was an apparent trend for slightly longer sleep latencies in hM3Dq-transduced mice, there were no significant effects of chemogenetic manipulations on other features of sleep architecture (**Figure 2C-E**, **Figure 3C-E**).

**Figure 2:**
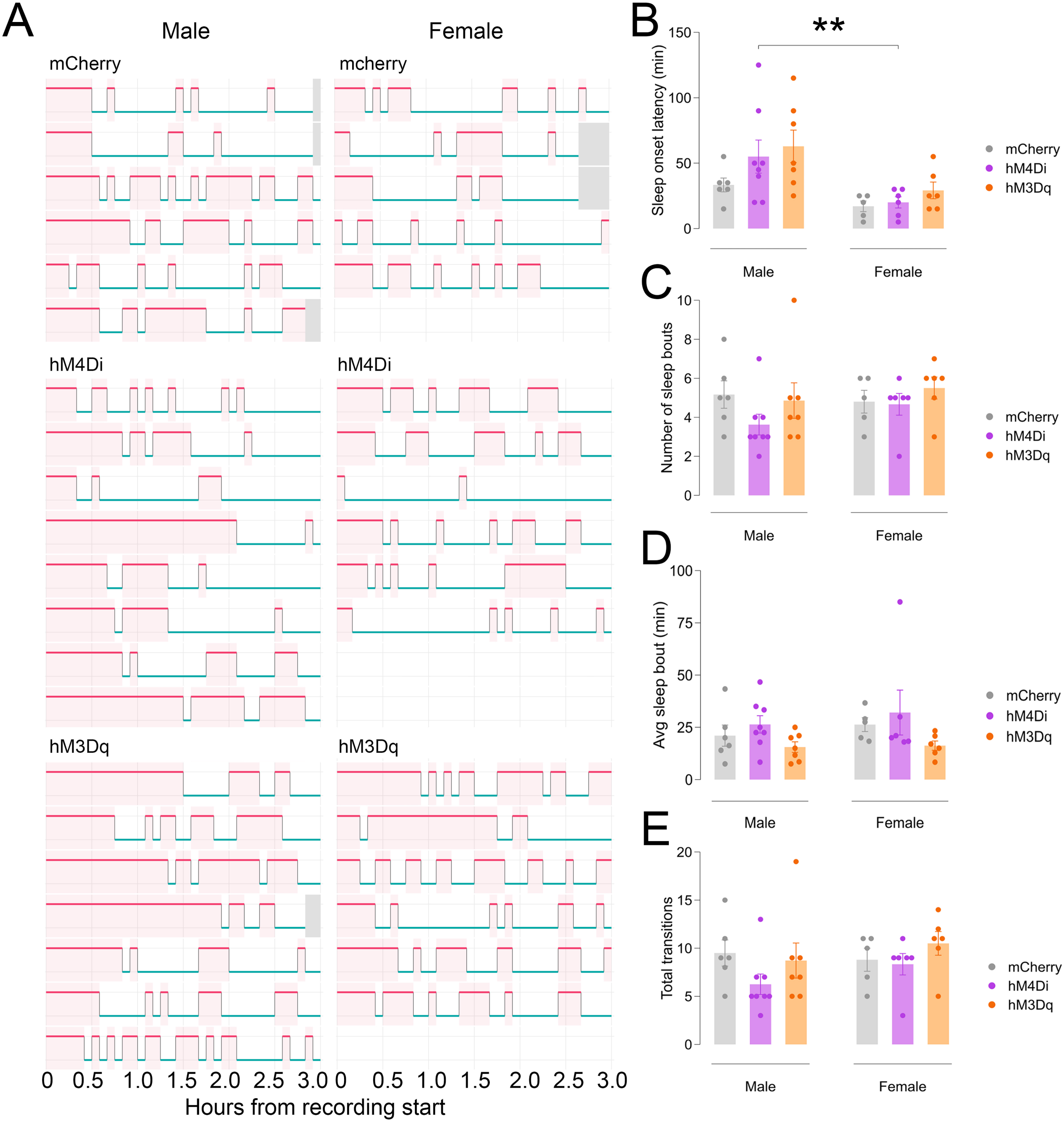
Sleep architecture features following post-OLM training CNO administration. ***A -*** Sleep-wake patterns observed for individual Ox/Hcrt-Cre transgenic male and female mice over the first 3 h following OLM training and CNO administration. Red, blue, and grey indicate visually scored sleep, wake, and no observation respectively. ***B -*** Sleep latencies after CNO in min. 2-way ANOVA, main effect of experimental condition: *F*(2, 32) = 2.25, *p* = 0.12, *η^2^_p_* = 0.12, *** indicates main effect of sex: *F*(1, 32) = 13.04, *p* = 0.001, *η^2^_p_* = 0.29. ***C -*** Number of observed sleep bouts observed over the first 3 h after CNO administration. ***D -*** Mean observed sleep bout duration in min over the first 3 h after CNO administration. ***E -*** Total number of sleep → wake and wake → sleep transitions observed over the first 3 h after CNO administration.

### Chemogenetic manipulations of lateral hypothalamus Ox/Hcrt neurons’ activity differentially impact CFM consolidation in male vs. female mice

Because previous work indicates that post-learning sleep amount predicts the success of memory consolidation (Rolls et al., 2011; Martinez et al., 2023), we compared memory metrics for both OLM and CFM consolidation between male and female mice in each experimental condition. We found that measures of OLM consolidation were not robust across groups, including mCherry controls (**Figure 4-1**) - i.e., there was no consistent increase in preference for the object displaced to a novel location at OLM testing - with the only exception being hM4Di-expressing male mice (*t*(6) = 4.79, BH-adjusted *p* = 0.018 for training vs. testing object preference). Thus, while OLM consolidation metrics (i.e., changes in object preference between training and testing) did not differ significantly by experimental condition (2-way ANOVA, *F*(2, 29) = 0.14, *p* = 0.87) or sex (*F*(1, 29) = 1.08, *p* = 0.31; condition × sex interaction effect (*F*(2, 29) = 1.28, *p* = 0.29), we considered this to be an inconclusive result. For this reason, we focused our analysis on behavioral measures of CFM consolidation - i.e., the increase in freezing from the pre-shock period during CFC to CFM testing 24 h later (**Figure 4A**).

As shown in **Figure 4-2**, all experimental groups showed a significant increase in freezing behavior both immediately following foot shock within CFC, and 24 h later upon return to the shock context 24 h later (all within-group adjusted *p* < 0.002). Surprisingly, hM3Dq and hM4Di activation following CFC had differential effects on CFM consolidation in male and female mice. As shown in **Figure 4B**, male hM3Dq-expressing mice tended to have higher levels of freezing than both mCherry controls and hM4Di mice, while female hM3Dq- and hM4Di-expressing mice showed lower and higher freezing levels, respectively (2-way ANOVA, main effect of experimental condition: *F*(2, 32) = 0.44, *p* = 0.65, main effect of sex: *F*(1, 32) = 0.17, *p* = 0.69; condition × sex interaction effect: *F*(2, 32) = 7.50, *p* = 0.002, *η^2^_p_* = 0.32; Šidák’s *post hoc* test, female hM3Dq vs. hM4Di - *p* = 0.048, male hM3Dq vs. hM4Di - *p* = 0.11, male hM3Dq vs. mCherry - *p* = 0.14). In an exploratory analysis, we asked whether sleep time after CFC predicted the success of CFM consolidation. Across the 3 experimental groups, total post-CFC sleep measured in the 3-h post-CNO measurement interval was not significantly correlated with changes in freezing across the 24 h retention interval, for either sex (although a strong trend for a significant positive correlation between these values in females only; **Figure 4-3**). Total sleep during 3 h after contextual fear conditioning was not significantly correlated with the change in freezing from pre-shock baseline to 24-h retrieval in either sex (males: Pearson’s *r* = −0.16, *p* = 0.50, *n* = 21; females: *r* = 0.414, *p* = 0.099, *n* = 17). Interestingly, however, while the estimated *r*-value was positive for females, it was negative for males. These results strongly suggest that the effects of chemogenetic Ox/Hcrt neuron activity manipulations on post-CFC sleep, which are similar in males and females, are associated with very different impacts on CFM consolidation in the the two sexes.

**Figure 3:**
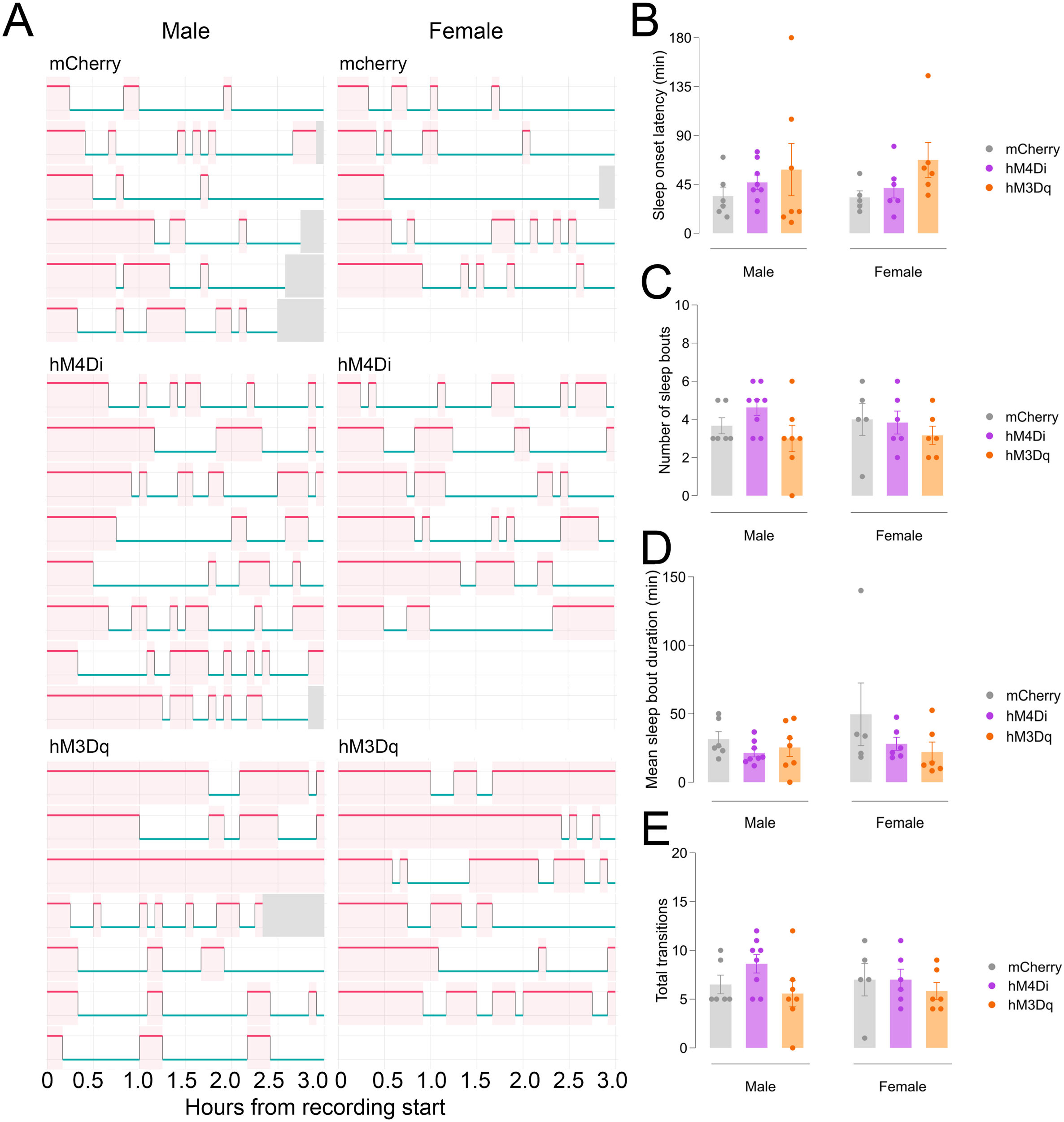
Sleep architecture features following post-CFC CNO administration. ***A -*** Sleep-wake patterns observed for individual Ox/Hcrt-Cre transgenic male and female mice over the first 3 h following CFC and CNO administration. Red, blue, and grey indicate visually scored sleep, wake, and no observation respectively. ***B -*** Sleep latencies after CNO in min. ***C -*** Number of observed sleep bouts observed over the first 3 h after CNO administration. ***D -*** Mean observed sleep bout duration in min over the first 3 h after CNO administration. ***E -*** Total number of sleep → wake and wake → sleep transitions observed over the first 3 h after CNO administration.

## Discussion

Because loss of sleep in the hours following multiple forms of single-trial learning is known to disrupt memory in mice (Graves et al., 2003; Vecsey et al., 2009; Rolls et al., 2011; Havekes et al., 2016; Ognjanovski et al., 2018; Delorme et al., 2021a; Wang et al., 2024), we tested whether manipulations to lateral hypothalamus Ox/Hcrt neurons’ activity would affect post-learning sleep and memory storage. The present studies are among relatively few to compare these effects in male vs. female mice. The clearest effect of these chemogenetic manipulations was on post-learning sleep: mice expressing hM3Dq in Ox/Hcrt neurons spent less time asleep in the hours following either OLM training or CFC (**Figure 1**). This effect, measured using visual scoring of sleep, mirrors a recent polysomnographic study, in which chemogenetic Ox/Hcrt neuronal activation in male mice increased wake time and decreased both NREM and REM sleep (Sasaki et al., 2011). The time course over which these chemogenetic effects were observed was 3 h - the duration of time over which behavior was monitored in this study. Our data illustrate that these effects are consistent between males and females.

While chemogenetic activation of Ox/Hcrt neurons similarly affected the sleep of male and female mice, the cognitive consequences of chemogenetic manipulations appeared to differ between sexes. Namely, chemogenetic activation or Ox/Hcrt neurons seemed to improve CFM consolidation in male mice - leading to a strong trend for greater freezing behavior during testing - while this same manipulation reduced CFM metrics in female mice (**Figure 4**). Together, these findings show that chemogenetically activating Ox/Hcrt neurons after learning reduces early post-learning sleep - consistent with previous studies (Rolls et al., 2011; Sasaki et al., 2011) - but raise questions about how this manipulation affects later memory performance, and why these effects differ between males and females.

**Figure 4:**
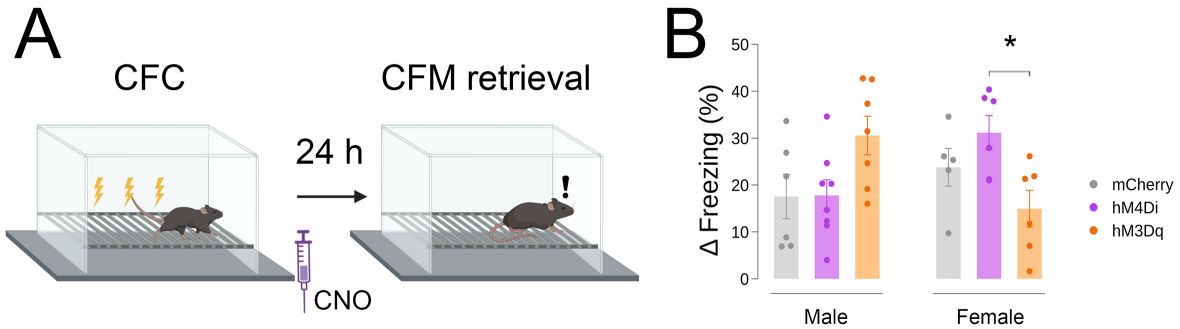
Chemogenetic activation of Ox/Hcrt neurons after CFC has opposite effects on CFM consolidation in male and female mice. ***A*** *-* CFC, CNO administration, and CFM testing paradigm. ***B*** *-* Change in freezing during CFM testing, normalized to pre-shock levels for each mouse during CFC (Δfreezing = CFM test period *−* pre-shock, % of total recording time). 2-way ANOVA, sex *×* experimental condition interaction effect: *F*(2, 32) = 7.50, *p* = 0.002, *η^2^_p_* = 0.32; Šidák’s *post hoc* test, female hM3Dq vs. hM4Di - *p* = 0.048, male hM3Dq vs. hM4Di - *p* = 0.11, male hM3Dq vs. mCherry - *p* = 0.14). Additional information shown in Extended Data Figure 4-1, 4-2, and 4-3).

Previous studies have consistently shown that post-CFC sleep disruption (e.g., gentle handling during the 3-h time window quantified here) can interfere with the consolidation of CFM. However, these studies either used male mice only (Vecsey et al., 2009; Qureshi and Jha, 2017; Ognjanovski et al., 2018; Delorme et al., 2021a) or reported no differences in the impact of sleep deprivation on CFM between males and females (Graves et al., 2003; Wang et al., 2024). Here, we find that a manipulation that similarly disrupts sleep in males and females (**Figures 1-3**) has distinct effects on their CFM consolidation - enhancing and disrupting consolidation in male and female mice, respectively (**Figure 4**). What could explain these differences?

One possible cause of the differing effects of chemogenetic activation of Ox/Hcrt neurons on CFM consolidation is that the underlying neurobiological mechanisms involved in consolidation differ between males and females. Recent data suggest that activity in the dorsal hippocampus - a structure critical for CFM storage - differs between males and females in the first hours after CFC (McDonald et al., 2026). Hippocampal protein degradation, histone acetylation and gene expression changes after CFC are differentially required for CFM consolidation between male and female rodents (Sase et al., 2019; Martin et al., 2021). There is also evidence that neuropeptide signaling may play different roles in consolidation in males and females. For example, neurokinin peptide signaling in the central amygdala following CFC has been shown to differentially impact CFM consolidation in male vs. female mice - supporting it and limiting it, respectively (Florido et al., 2021).

A second plausible explanation is that differences in the Ox/Hcrt system between male and female mice are responsible for sex-specific cognitive consequences of chemogenetic manipulations. The development and adult anatomy of the lateral hypothalamus Ox/Hcrt population differs between males and females (Brownell and Conti, 2010). The distribution of Ox/Hcrt receptors in the brain and physiological Ox/Hcrt release may also exhibit sex differences in rodents (Zhang et al., 2024). Currently available data suggests that brain Ox/Hcrt signaling in the brain modulates various aspects of fear memory processing - including fear acquisition (Oliveira et al., 2026) extinction (Shi et al., 2018) and behavioral expression (i.e., freezing) (Soya et al., 2017). However, these studies focused solely on males - data relevant to Ox/Hcrt’s role in female fear memory processing is virtually unknown. Sex differences in the Ox/Hcrt system’s function are described in the context of stress response models, and appear to underlie some cognitive consequences of stress (Grafe et al., 2017; Yaeger et al., 2026). Given these differences in the structure and function of the Ox/Hcrt system, it is reasonable to assume that chemogenetic manipulations could have sex-specific impacts on memory consolidation.

Another possibility is that chemogenetic manipulations in male vs. female mice led to subtly different sleep phenotypes, which could not be detected using our present (limited) methodology. For example, it is plausible that while total amount of sleep is similarly affected between males and females, the relative proportion of REM and NREM sleep (Martinez et al., 2023), the extent of sleep fragmentation (Rolls et al., 2011), or the effects on specific sleep oscillations important for CFM consolidation (Ognjanovski et al., 2014; Boyce et al., 2016; Ognjanovski et al., 2017; Xia et al., 2017; Ognjanovski et al., 2018)-all sleep features not measured in the present study - may nonetheless differ between the sexes. Such differences, beyond the effects we observe on sleep amounts, could contribute in meaningful ways to differential effects of Ox/Hcrt neuron chemogenetic manipulations on CFM consolidation.

A final, possible cause of the differential impact on consolidation could be due to a more technical issue. Specifically, CNO pharmacokinetics and metabolism may differ between males and females, with available data suggesting that females have higher levels of bioavailable CNO (and/or metabolite clozapine) at the same dosage (Cea Salazar et al., 2023).

Our present study has some important limitations. The limitations of the methodology used for quantifying sleep means that there is no way to attribute CFM consolidation deficits, present in female mice only, to specific sleep features disrupted by chemogenetic activation. A prior study using polysomnography tested Ox/Hcrt neuron optogenetic activation following training on a novel object recognition (NOR) task. The authors attributed disrupted consolidation with this intervention to sleep fragmentation, rather than sleep suppression *per se* (Rolls et al., 2011). While our data cannot provide a full characterization of sleep fragmentation, our exploratory analysis suggests that at least for females, consolidation could be proportional to post-training sleep time (**Figure 4-3**) - which is not inconsistent with the previous study’s findings (Rolls et al., 2011). Another limitation of the present study is that we were unable to assess effects of chemogenetic activation or inhibition on more than one form of memory consolidation. This is due to the fact that in our hands, performance of both male and female control mice on the OLM task was unreliable. Future studies will be needed to test effects of chemogenetic activation on consolidation of both sleep-dependent and non-sleep dependent memories, and examine whether these effects vary between males and females. Finally, these studies do not identify the mechanism or mechanisms underlying the distinct, sex-specific effects of chemogenetic activation on CFM consolidation. Thus, future studies will be needed to clarify whether, and how, the factors described above contribute to the sex differences in memory disruption caused by Ox/Hcrt neuron activation.

## Author contributions

AVM and SJA designed experiments. AVM, JTN, JC, AW, SM, NT, and NF carried out experiments. AVM carried out data analysis. AVM and SJA wrote the manuscript.

## Funding sources

Financial support for this work was provided by a Rackham Merit Fellowship to AVM from the University of Michigan, and research grants R01NS118440, R01MH135565, and R21 NS143254 to SJA from the National Institutes of Health.

## Acknowledgements

We are extremely grateful to Drs. Shelly Flagel and Natalie Tronson (University of Michigan) for providing valuable and timely feedback on this manuscript. The authors would like to thank Drs. Paulette Goforth (University of Michigan) and Gina Leinninger (Michigan State University) for providing Ox/Hcrt-Cre transgenic mice for these studies. Schematic images illustrating study design were made using Biorender.

## Extended data figure legends

**Figure 4-1:**
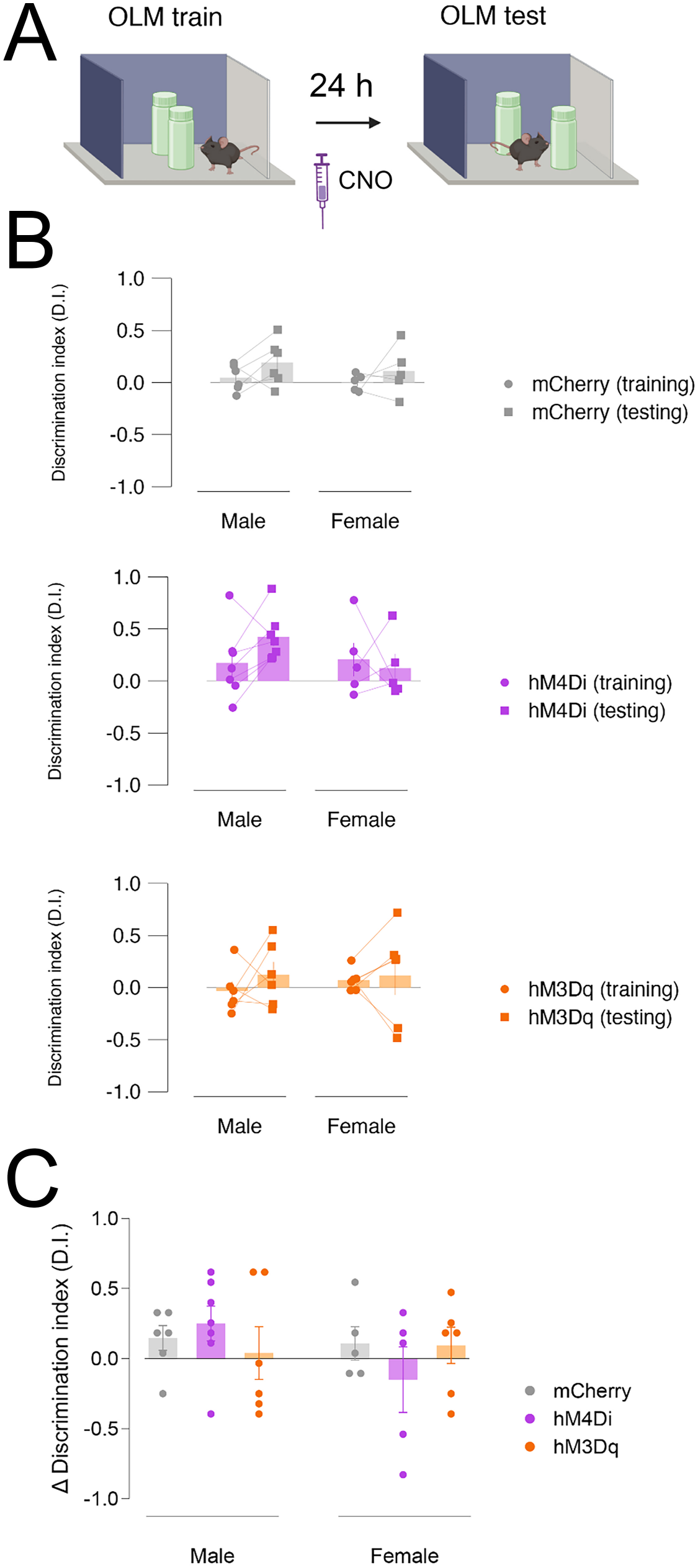
OLM training and testing data. ***A -*** OLM training, CNO administration, and OLM testing paradigm. ***B -*** Discrimination indices (DIs) for training and testing phases for each experimental group. Positive values indicate more time spent exploring the moved vs. unmoved object. ***C -*** Changes in DI (ΔDI) between training and testing for each of the experimental groups. *n* = 36 (2 mice were excluded due to subthreshold exploration amounts during either training or testing)

**Figure 4-2:**
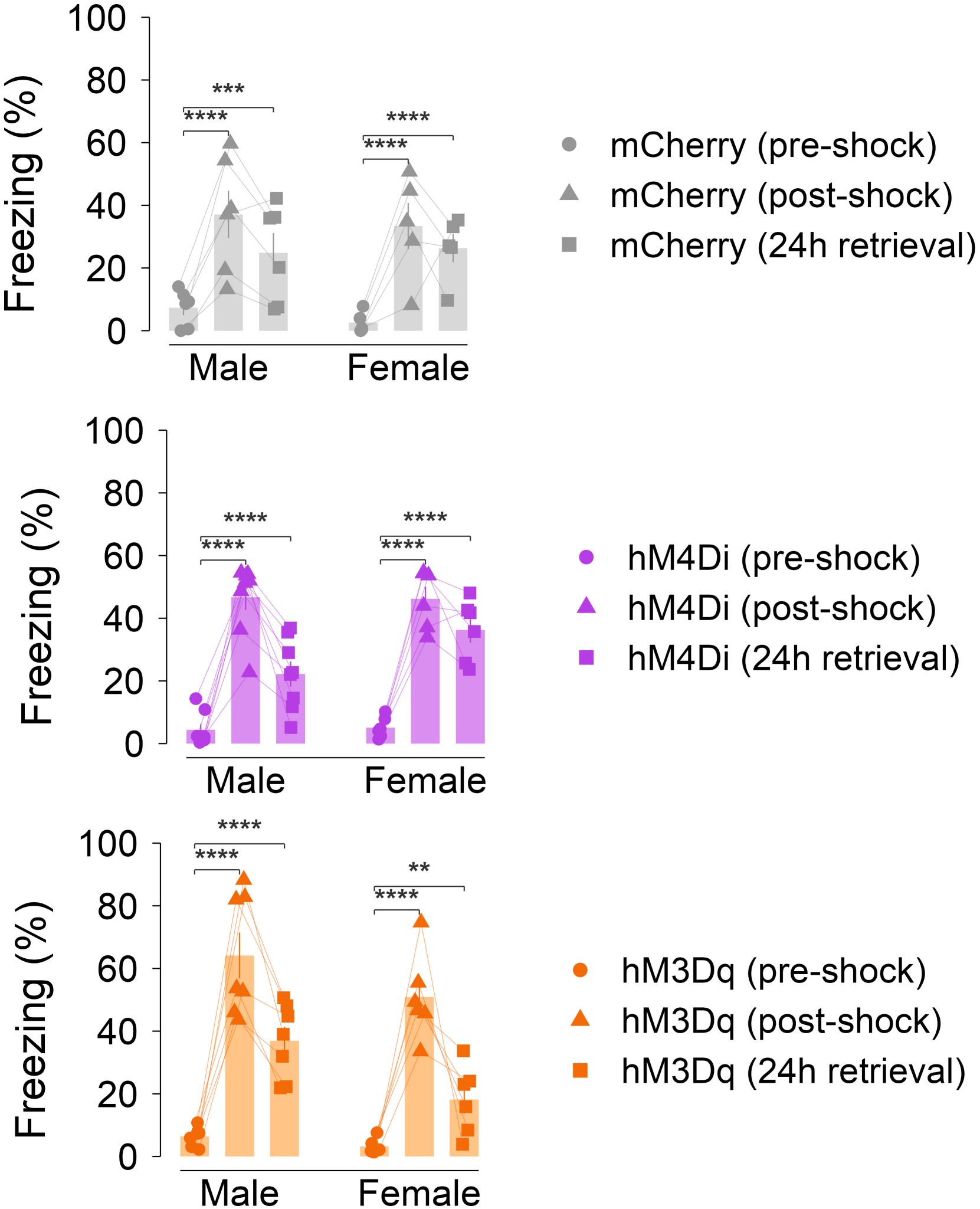
Freezing behavior across all experimental phases for CFM. Freezing behavior, expressed as a % of total recording time, during pre- and post-shock phases of CFC and during subsequent CFM testing.

**Figure 4-3:**
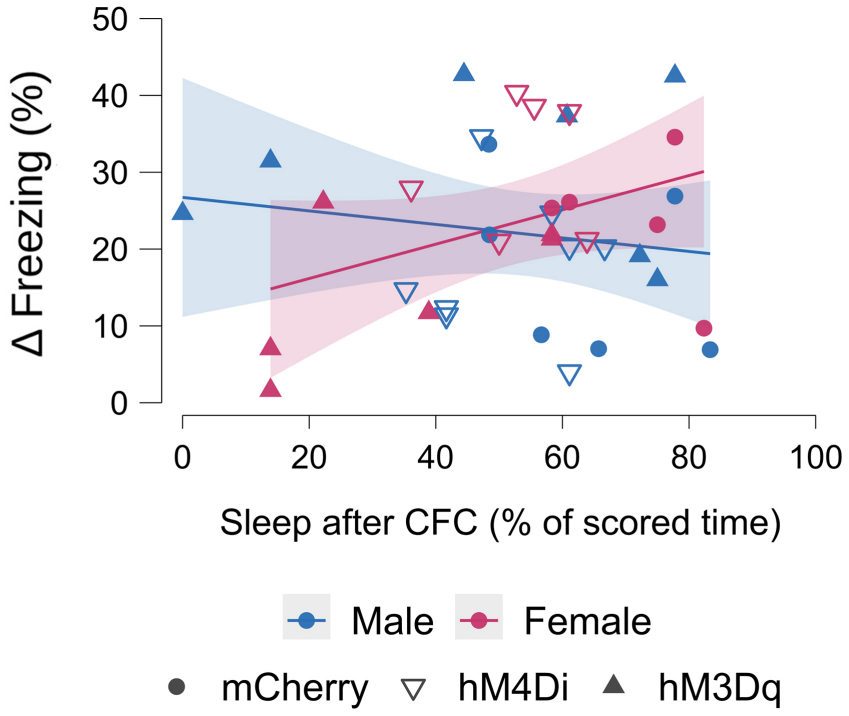
Relationships between post-CFC sleep amount and CFM consolidation measures for individual mice. Correlations are shown separately for males and females in the three experimental groups.

## Notes

### Competing Interest Statement

The authors have declared no competing interest.

